# Foliar suppression of grey mold by *Aureobasidium pullulans* across strawberry cultivars

**DOI:** 10.64898/2026.11.28.769577

**Authors:** Robert N. Schaeffer, Zoe Smutko, Helen Vaughan, Emily C. Burgess, Michelle M. Grilley, Mark Kindred, Sagar Jadhav, Monica Borghi, Brent L. Black, Jennifer R. Reeve

## Abstract

Grey mold (*Botrytis cinerea*) is a primary driver of pre- and post-harvest loss in strawberry. Microbial biological control agents represent a sustainable alternative for disease management to copper-based and synthetic fungicides commonly employed. *Aurebadisium pullulans*, an ascomycete yeast, has shown promise in mitigating plant diseases across several agricultural crops, including strawberry. Its efficacy however can be variable and may be tied cultivar identity. In this study we evaluated the performance of *A. pullulans* as a protective agent against grey mold across nine strawberry cultivars (Archer, Cabot, D’Light, Darselect, Festival, Galletta, Keepsake, Seascape, and Stella) using a detached leaf disk assay. This assay was coupled with analysis of β-1,3-glucanase and chitinase gene expression to understand how *A. pullulans* performance may be tied to cultivar-dependent patterns of defense induction.

*Aureobasidium* was effective at suppressing grey mold across cultivars; however, the magnitude of suppression varied with cultivar background, as the greatest reduction in severity was observed in Archer, Cabot, and D’Light, which were also the most susceptible to grey mold infection. *Aureobasidium* application largely elevated both β-1,3-glucanase and chitinase expression, with the most pronounced responses observed in Darselect and Seascape. Combined, our results suggest that *Aureobasidium*-mediated protection against grey mold may operate through direct and indirect modes of action across strawberry cultivars.

## Introduction

Strawberry (*Fragaria* x *ananassa* Duch.; Rosaceae), a perennial herbaceous plant, is an economically important soft fruit crop that is widely sought after for both its taste and nutritional benefits. With an annual production value that exceeds $3.42 billion in the U.S. alone (USDA NASS 2024), strawberries are an important dietary source of antioxidants, macro- and micronutrients, as well as vitamins for consumers (Basu et al. 2014; Giampieri et al. 2012). In open- and closed-production systems however, strawberry yields are threatened by numerous pathogens, including bacteria, fungi, viruses, and nematodes. Among them, the necrotrophic fungus *Botrytis cinerea*, causal agent of grey mold, is perhaps the most devastating (Petrasch et al. 2019). The pathogen is capable of infecting flowers, fruit, vegetative tissues, and senescing organs, and is a persistent threat across the entire production chain from farm to market (Feliziani and Romanazzi 2016). Unless treated with fungicides, the pathogen can easily cause flower and fruit losses that exceed 80% under the right conditions (Ries 1995).

Fungicide application is the most common management approach for *B. cinerea* control, with producers drawing upon synthetic (e.g., anilinopyrimidines and strobilurins) and copper-based products. Increasing levels of fungicide resistance (Fernández-Ortuño et al. 2014; Pokomy et al. 2016), legal restrictions (Beckerman et al. 2023; Hermann and Stenzel 2019), and shifts in consumer demand however have prompted exploration of alternative solutions for disease management (Samtani et al. 2019; Wang et al. 2017). Microbial biological control agents (mBCA) represent a sustainable alternative to synthetic and copper-based fungicides and have shown promise in limiting *B. cinerea* establishment and infection in strawberry (Adkaram et al. 2002; Iqbal et al. 2021; Peng and Sutton 1991; Sylla et al. 2015). This control is achieved through diverse modes of action, including antibiosis, microbial competition for nutrients, and induction of host defenses, such as generation of reactive oxygen species and enzyme production (e.g., chitinase) (Kohl et al. 2019; Legein et al. 2020).

Among mBCAs evaluated to date, the yeast-like fungus *Aureobasidium pullulans* has shown considerable effectiveness in its ability to suppress plant pathogens and has been increasing adopted for use in integrated pest management schemes (Di Francesco et al. 2023; Kunz et al. 2024; Temple et al. 2020). With respect to grey mold, several studies to date have demonstrated its ability to antagonize *B. cinerea* and reduce disease severity under field, greenhouse, and cold storage conditions (Di Francesco and Mari 2014; Di Francesco et al. 2020; Zhang et al. 2010), including for strawberry (Iqbal et al. 2021; 2022; 2023a; 2023b). Recent evidence suggests that the mechanisms underlying *Aureobasidium*’s suppressive effect in strawberry are likely its secretion of volatile compounds, extracellular proteases, enzymes, and/or secondary metabolites with antifungal properties (Iqbal et al. 2023b). *Aurebasidium-*mediated protection against grey mold may also be indirect however, and tied to induction of host defenses, as observed in pear (Zeng et al. 2024). In addition to characterizing mBCA-produced metabolites for improved formulations, knowledge of cultivar-dependent performance is also imperative, as mBCA efficacy may be tied to the microbe’s ability to effectively establish within the phyllosphere, in addition to how the host reacts (Pressecq et al. 2025).

In this study we examined *Aureobasidium-*mediated resistance to grey mold across a panel of nine strawberry cultivars (‘cv’; Archer, Cabot, D’Light, Darselect, Festival, Galletta, Keepsake, Seascape, and Stella). To achieve this, we used a detached leaf disk assay (Peng and Sutton 1991), complemented with an analysis of defense induction through measurement of β-1,3-glucanase and chitinase gene expression, as these two enzymes are antifungal in nature and target components of a fungal pathogen’s cell wall. The results of this study reveal cultivar-dependent performance of *Aureobasidium* against *B. cinerea*, and that suppression may operate through direct and indirect modes of action.

## Methods

### Plant Growth and Care

Bare root plants of nine strawberry cultivars were secured from the following sources: Archer, Cabot, D’Light, Galletta, Keepsake and Stella were secured from Indiana Berry (Plymouth, IN), Festival Shastina and Stella were secured from Lasson Canyon (Redding, CA) and Darselect was secured from Nourse Farms (Whately, MA). Plants were rooted in a 2:1:1 mixture of peatmoss, perlite and vermiculite. Dolomitic limestone was included in the planting media at a rate of 1 kg / 0.17 m^3^. The plants were grown for plug plant production in an elevated planting bed system constructed of PVC rain gutters in the research greenhouse facility at Utah State University (Logan, UT, U.S.) in March of 2023 (Rowley et al. 2010). Plants were spaced ∼23 cm apart in the gutters, 19-20 plants per gutter, and fertigated through an automated drip system [3-8 min, three times per day depending on plant size with 100 ppm Peters^®^ Professional nutrient solution (21-5-20; ICL Americas, St. Louis, MO, U.S.)]. Temperature in the greenhouse was maintained at ∼24°C and above, with a 16 hr photoperiod for growth. Plant pests (aphids and whiteflies) were managed as needed with a combination of Neem oil, Triple Action (Fertilome Green; Bonham, TX, U.S.), and Pyganic Specialty (McLaughlin Gormley King Company; Minneapolis, MN, U.S.) per label instructions.

### Leaf Disk Assay

We adopted a detached leaf-disk assay from Peng and Sutton (1991), with modifications, to evaluate the microbial biocontrol agent (mBCA, *Aureobasidium pullulans*) across nine strawberry cultivars (10 plants per cultivar, 90 plants total). Fully expanded trifoliate leaves were harvested from greenhouse-maintained strawberry plants, washed with deionized (DI) H_2_O, surface-sterilized in 70% ethanol for 5 s, dipped in 10% bleach for 60 s, and rinsed in DI H_2_O. Following rinsing, 1-cm-radius leaf disks were punched from leaves (60 disks per cultivar across 10 plants, comprising 30 mBCA-treated and 30 Control disks per cultivar). Disks for the mBCA treatment were dipped in a cell suspension (10^5^ cells/mL; combination of strains DSM14940 and DSM14941 from Blossom Protect™; Westbridge Agricultural Products, San Jose, CA, U.S.), whereas control disks were exposed to a 1/8-strength Ringer’s solution (Thermo Fisher Scientific, Waltham, MA, U.S.). Disks were arranged on paraquat (MilliporeSigma, Burlington, MA, U.S.)–chloramphenicol (Thermo Fisher Scientific, Waltham, MA, U.S.) amended potato dextrose agar (PDA; Becton, Dickinson and Company, Franklin Lakes, NJ, U.S.) plates, prepared by dissolving 5 g agar, 20 mg paraquat, and 200 mg chloramphenicol in 1 L of DI H_2_O following a modified Bannon (1978) protocol, with ten disks per plate and six plates per cultivar (three mBCA and three Control plates; 540 disks total). Plates were incubated for 24 h (22.5 ^∘^C, 12 h light/dark cycle), after which disks were inoculated with 30 μL of *Botrytis cinerea* (10^5^ cells/mL). After 7–10 days of additional incubation under the same conditions, *B. cinerea* sporulation was assessed independently by two observers (Obs1 and Obs2) based on the incidence and density of conidiophores on each leaf disk using a 0–10 coverage scale in 0.5-point increments (n =1,080 total ratings), where 0 indicated no visible conidiophores/growth and 10 indicated complete coverage of the disk.

### Gene Expression Analysis

For analyses of defensive gene expression, we used a modified protocol to examine β-1,3-glucanase and chitinase activity (Yamamato et al. 2014). To perform this analysis, a separate set of strawberry leaves were used that were treated with either *A. pullulans* or control (Ringer’s) solution. This treatment process mirrored the approach used for leaf preparation in the detached leaf disk assay. Once treated, Day 0 (D0) leaves were immediately flash frozen in liquid nitrogen (N) and then stored in a -80°C freezer until processing. The other treated leaves were placed on agar plates and harvested two (D2) and four (D4) days later. As with D0 leaves, these were flash frozen in liquid nitrogen upon removal from the incubator and then stored in a -80°C freezer for later processing.

For total RNA isolation from strawberry leaves, the leaves were frozen with liquid nitrogen and homogenized using mortar and pestle. Total RNA was isolated from the 100 mg samples using 1.3 mL of extraction buffer [2% cetyltrimethylammonium bromide (CTAB), 100 mM tris(hydroxymethyl)aminomethane hydrochloride (Tris-HCl) pH 8.0, 3 M sodium chloride (NaCl), 25 mM ethylenediaminetetraacetic acid (EDTA) pH 8.0, 3% polyvinylpyrrolidone (PVP)-40, and 2 µL β-mercaptoethanol], and the mixture was incubated at 65 °C for 45 min. Total RNA isolation was performed with phenol:chloroform:isoamyl alcohol (25:24:1) and precipitated with lithium chloride (LiCl), and washed with ethanol (Jadhav et al., 2025). First-strand cDNA was prepared from one µg of total RNA using an Applied Biosystems High-Capacity cDNA Reverse Transcription Kit according to the manufacturer’s instructions. qRT-PCR assays were performed with PowerTrack SYBR Green Master mix (Thermo Fisher, Waltham, MA, U.S.) and QuantStudio3 thermocycler (Applied Biosystems, NY, U.S.) with the following conditions: stage I, 50 °C for 2 min; stage II, 95 °C for 10 min; stage III, 95 °C for 30 s, 60 °C per 30 s both repeated 45 times. Nucleotide sequences for primers used were: FaACT (5’-GTGCGACAATGGAACTGGAA-3’ and 5’-CTTTCTGCCCCATACCAACC-3’, corresponding to bases 33–52 and 147–138 of *Fragaria* x *ananassa* actin, GenBank accession no. JN616288), FaBG (5’-ATCTGCGGGTGTCTGCTATG-3’ and 5’-TAAGGGCTTCCAAGGTTGCT-3’, corresponding to bases 153-172 and 286-267 of *Fragaria* x *ananassa* β-1,3-glucanase, GenBank accession no. AY170376), and FaCHI (5’-GATGCCCTCGGCTCTTACAC-3’ and 5’-CGCAGTAGGTGGCCTTTTCT-3’, corresponding to bases 325-344 and 469-450 of *Fragaria* x *ananassa* class IV chitinase, GenBank accession no. JN415653). A melting curve was run at the end of the cycles as an additional check point for primer specificity. Actin expression levels were used for normalization. Expression levels of each gene in treatment samples and control samples were determined as the number of amplification cycles needed to reach a fixed threshold using the standard curve method, and then the relative to control values were calculated and presented as 2^−ΔΔCt^ (Livak and Schmittgen 2001).

### Statistical Analyses

All analyses were performed using R statistical software (R Core Team 2024). Generative AI assistance (Gemini, Google) was used solely to assist with code review, troubleshooting, and figure-plotting code during data visualization; all statistical models, data summaries, and final figures were verified by the authors. Scores for conidiophore coverage were evaluated across cultivars (cv. Archer, Cabot, Darselect, D’Light, Festival, Galletta, Keepsake, Seascape, and Stella; 10 plants per cultivar, 90 plants total) under two treatments (Control and mBCA), with six leaf discs per plant (three Control and three mBCA discs across plates) yielding 540 leaf discs. Each disc was scored independently by two observers (Obs1 and Obs2) on a 0–10 visual coverage scale in 0.5-point increments (n = 1,080 total ratings).

Inter-rater agreement (between Obs1 and Obs2) across all 540 paired leaf discs was quantified in R (irr package; Garner et al. 2026) using squared-weighted Cohen’s κ on half-point-scaled scores (kappa2, weight = “squared”) alongside a two-way single-score agreement intraclass correlation coefficient, ICC(A,1), with a 95% confidence interval (icc, model = “twoway”, type = “agreement”, unit = “single”).

To account for excess zero scores, right-skewed positive coverage values with sparse upper-tail ratings, and repeated observations within plants, raw scores were scaled to integer half-point units (0–20) and modeled using a zero-inflated truncated negative binomial mixed model (glmmTMB package in R; truncated_nbinom2 family with a log link; Brooks et al. 2017). The conditional submodel included Cultivar, Treatment (Control vs. mBCA), their Cultivar × Treatment interaction, and Observer as fixed effects, with a unique plant identifier (Cultivar × Plant, 90 levels) included as a random intercept; the zero-inflation submodel included Cultivar, Treatment, and Observer. Within-cultivar differences between Control and mBCA were assessed via estimated marginal means (emmeans package; Lenth and Piaskowski 2026) averaged across observers on the log scale with Tukey adjustment and back-transformed to response-scale ratios (Control / mBCA). All analyses were conducted in R with statistical significance evaluated at α=0.05.

For qRT-PCR data analysis, data were initially stored in Microsoft Excel and then analyzed in R, with expression over time analyzed via one-way ANOVA for each cultivar and gene separately. Packages multcompview, dplyr, and ggplot2 were used for testing differences among time points and visualizing data (Wickham 2009; Wickham et al. 2019).

## Results

### Inter-Rater Agreement on Disease Progression

Across all ratings performed by Observers 1 and 2, zero conidiophore coverage across the leaf disc surface (Response = 0.0) occurred in 44.8% of ratings overall, including 28.7% of Control ratings and 60.9% of mBCA ratings. Inter-rater agreement across the 540 paired discs demonstrated substantial weighted agreement (κ = 0.62, z =15.4, p < 0.001; exact agreement: 42.0%, within 0.5 score units: 75.6%) and high consistency across the 0–10 scale (ICC(A,1) = 0.905, 95% CI: 0.83--0.94, F_539,539_ = 24.7, p < 0.0001; Pearson r = 0.923, Spearman ρ = 0.744). Differences between observers was driven primarily by a higher frequency of zero scores for Observer 2 (61.5%) than for Observer 1 (28.1%; mean difference Obs2 - Obs1 = -0.35 ± 0.69).

### Zero-Inflated Truncated Negative Binomial Model

In the glmmTMB zero-inflated truncated negative binomial mixed model (AIC = 3499.3, BIC = 3658.8, logLik = -1717.7; Plant_ID random-intercept SD = 0.626, variance = 0.391; dispersion = 0.917), both treatment with the mBCA *Aureobasidium* and observer strongly increased the odds of zero conidiophore coverage in the zero-inflation submodel: Treatment - mBCA estimate =1.6983 ± 0.1523 (z = 11.154, p < 0.0001) and Observer - Obs2 estimate =1.7475 ± 0.1525 (z = 11.463, p < 0.0001), whereas positive score magnitude did not differ significantly between observers in the conditional submodel (ObserverObs2 = 0.1545 ± 0.1140, z = 1.356, p = 0.175). Relative to the reference cultivar Archer under Control, zero-inflation odds were higher in Darselect (1.3948 ± 0.3088, z = 4.517, p < 0.0001), Stella (1.2133 ± 0.3065, z = 3.959, p < 0.0001), Keepsake (0.9024 ± 0.3042, z =2.967, p = 0.0030), and Festival (0.8143 ± 0.3039, z = 2.680, p = 0.0074), and lower in D’Light (-0.9097 ± 0.3325, z = -2.736, p = 0.0062).

In the conditional severity submodel (referencing Archer under Control), baseline severity differed among cultivars, with higher conidiophore coverage in D’Light (0.9132 ± 0.3662, z = 2.493, p = 0.0126) and lower coverage in Darselect (-2.0618 ± 0.4997, z = -4.126, p < 0.0001), Festival (-1.4674 ± 0.4253, z = -3.451, p = 0.00056), Galletta (-0.8702 ± 0.4010, z = -2.170, p = 0.0300), and Seascape (-0.8394 ± 0.4084, z = -2.056, p = 0.0398). Significant Cultivar × Treatment interaction terms in the conditional submodel indicated stronger mBCA-associated reductions in positive severity for D’Light (-0.9785 ± 0.4269, z = -2.292, p = 0.0219) and Galletta (-1.2515 ± 0.5564, z = -2.249, p = 0.0245) relative to Archer.

### Cultivar-Specific Treatment Contrasts (mBCA vs. Control)

Treatment with the mBCA *Aureobasidium* significantly reduced conidiophore coverage in three cultivars: Galletta (ratio =4.671 ± 2.050, z = 3.508, p = 0.0005; median 0.5 [IQR 0.5--1.2] in Control vs. 0.0 [IQR 0.0--0.5] in mBCA), D’Light (ratio =3.555 ± 0.920, z = 4.904, p < 0.0001; median 4.0 [IQR 2.0--5.2] vs. 0.5 [IQR 0.0--2.0]), and Cabot (ratio =2.341±0.856, z=2.325, p=0.0201; median 2.0 [IQR 0.5--4.0] vs. 0.0 [IQR 0.0--0.5]). In contrast, within-cultivar conditional contrasts were found to be not statistically significant for cultivars Stella (ratio =2.384 ± 1.410, z = 1.470, p = 0.1414), Keepsake (ratio =1.873 ± 0.914, z = 1.286, p = 0.1984), Seascape (ratio =1.645 ± 0.694, z = 1.179, p = 0.2385), Archer (ratio =1.336 ± 0.456, z = 0.850, p = 0.3951), Festival (ratio =1.091 ± 0.493, z = 0.194, p = 0.8462), and Darselect (ratio = 0.582 ± 0.316, z = -0.998, p = 0.3184), although zero-score proportions were consistently higher under mBCA than Control across all cultivars.

### Patterns of Defense Gene Expression

Following treatment with *Aureobasidium*, nearly all cultivars exhibited elevated levels of β-1,3-glucanase (Figure 2) and chitinase (Figure 3) gene expression; though cultivars varied in the degree of expression, as well as their pattern over time. Among cultivars, expression of β-1,3-glucanase was highest post treatment in Cabot, Darselect, Galletta, Keepsake, Seascape, and Stella at D4, with Darselect exhibiting the most marked response to treatment with the mBCA, being 60 times higher than that observed in the controls (*P* < 0.05). After Darselect, Seascape similarly had high expression levels of β-1,3-glucanase, being approximately 50 times higher than the control (*P* < 0.05). In contrast, cultivars Archer, D’Light and Festival showed an opposite pattern, with expression of β-1,3-glucanase decreasing since treatment and being roughly equivalent to that observed in the controls.

**Figure 1.**
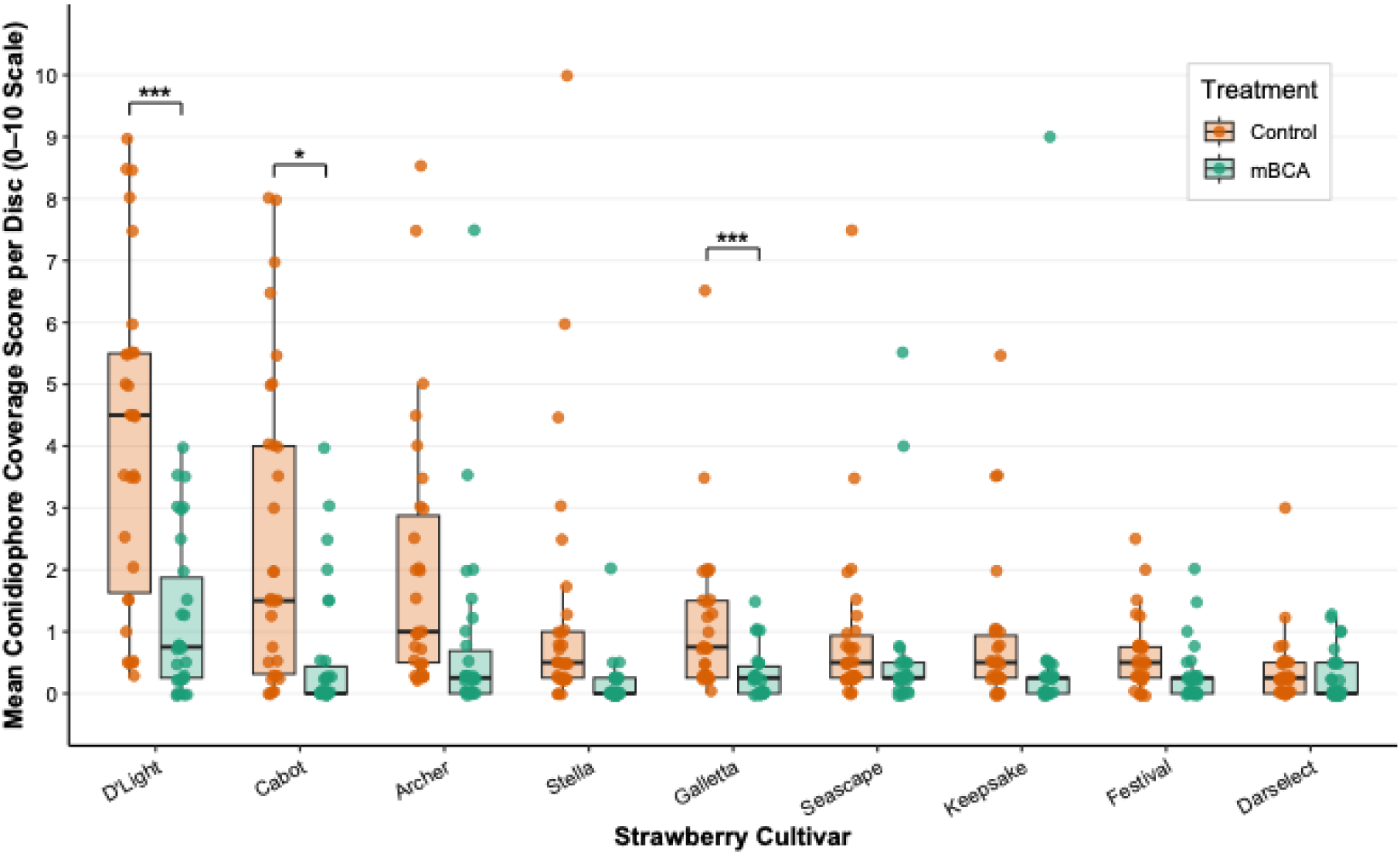
Effect of mBCA treatment on leaf-disc conidiophore coverage (0–10 scale) across nine strawberry cultivars. Points show disc-level means across two observers (n=30 discs per cultivar × treatment; 540 discs total from 90 plants), overlaid with boxplots showing the median, interquartile range, and 1.5×IQR whiskers, ordered by descending Control mean. Brackets denote significant Tukey-adjusted emmeans contrasts (Control / mBCA) from the glmmTMB zero-inflated truncated negative binomial model (* p < 0.05, *** p < 0.001).

**Figure 2.**
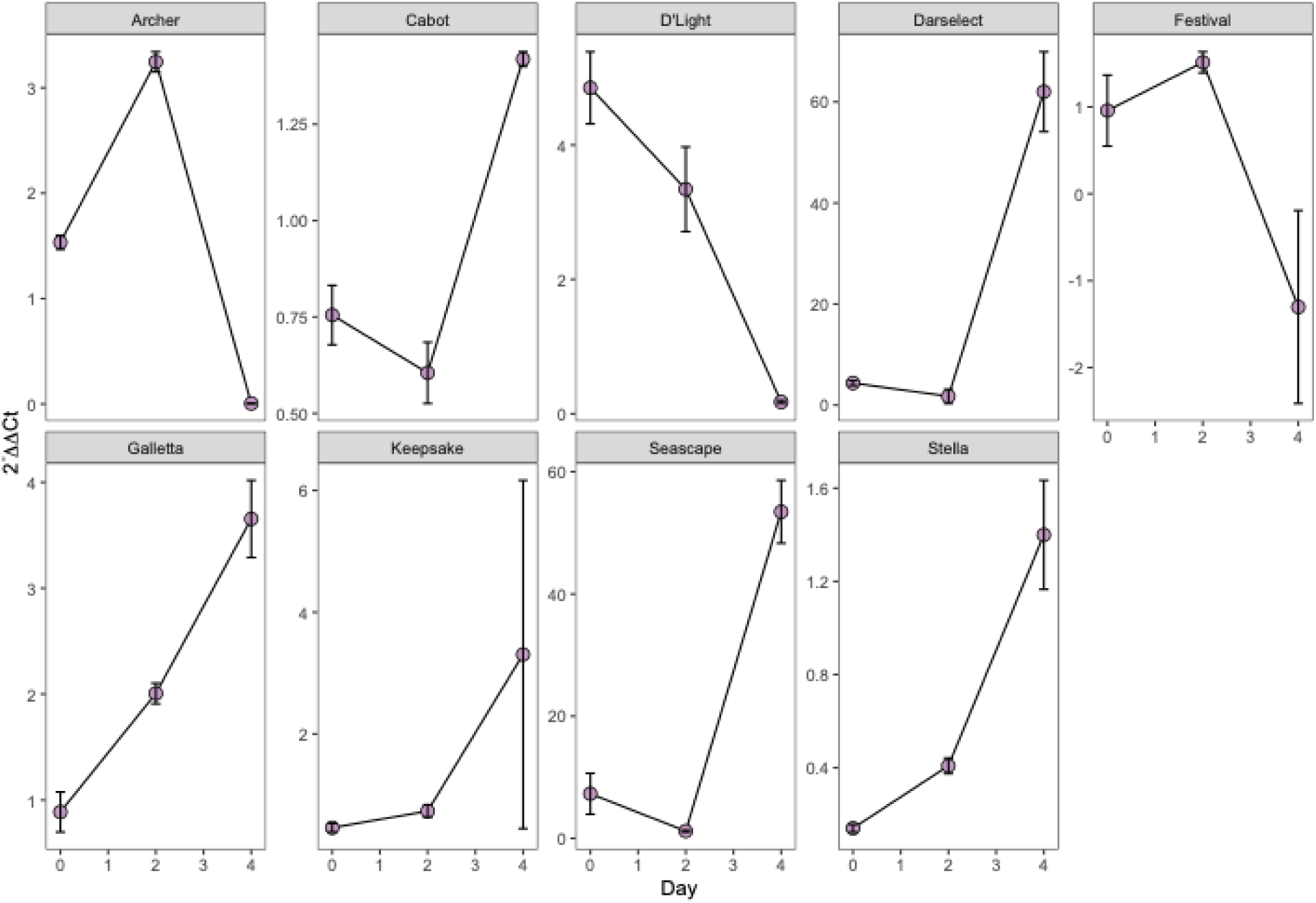
Induction of β-1,3-glucanase gene expression (measured as 2^−ΔΔCt^) in strawberry leaves following application with *Aureobasidium pullulans*. Leaves for each strawberry cultivar were treated with *A. pullulans* and total RNA was isolated on Day 0, 2, and 4 following treatments. Data are calculated as gene expression relative to control, which consisted of leaves being treated with Ringer’s solution. One-way ANOVA (P < 0.05) was utilized to calculate the levels of significance across time within cultivars. Dots indicate means and bars standard errors.

**Figure 3.**
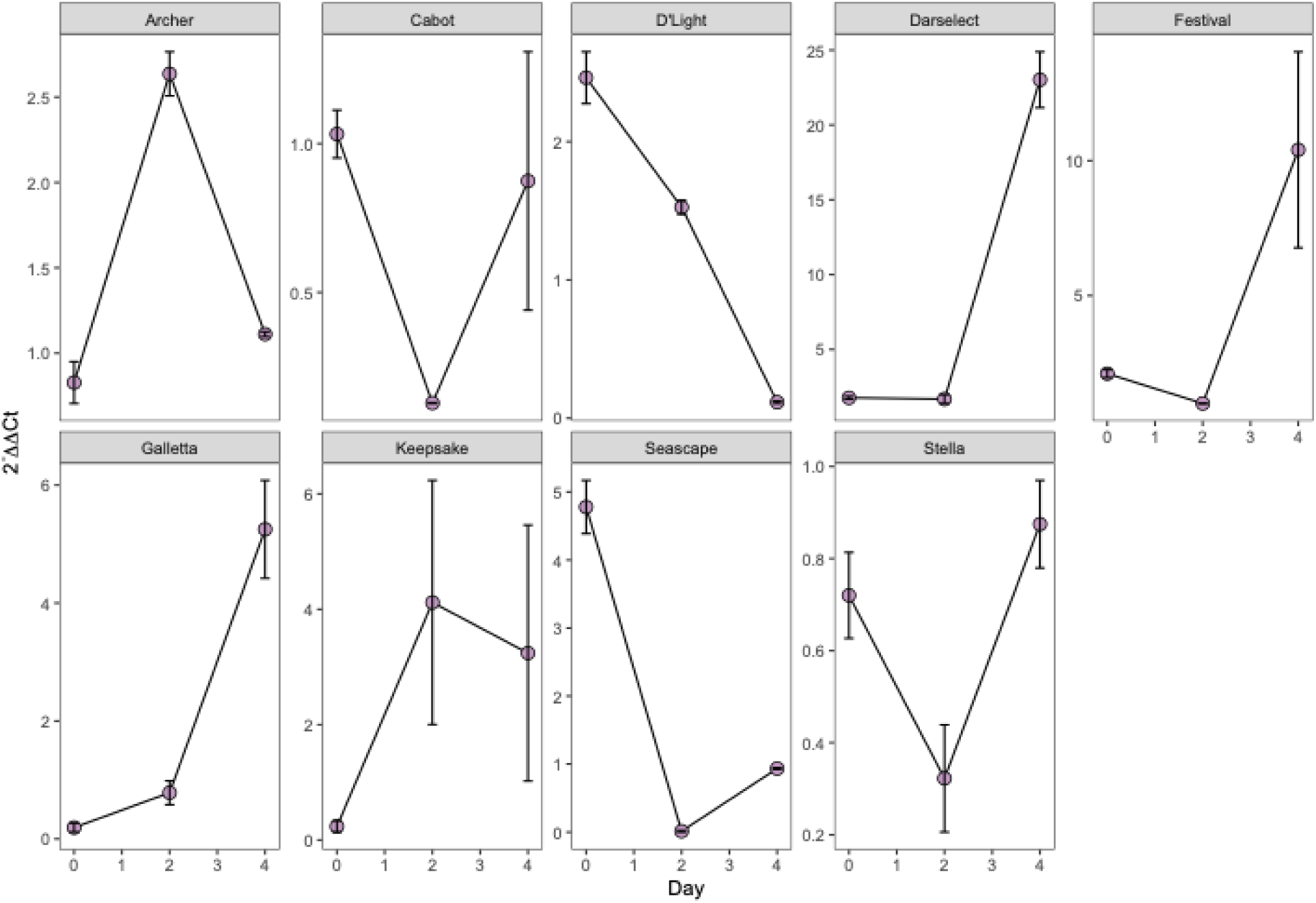
Induction of chitinase gene expression (measured as 2^−ΔΔCt^) in strawberry leaves following application with *Aureobasidium pullulans*. Leaves for each strawberry cultivar were treated with *A. pullulans* and total RNA was isolated on Day 0, 2, and 4 following treatments. Data are calculated as gene expression relative to control, which consisted of leaves being treated with Ringer’s solution. One-way ANOVA (P < 0.05) was utilized to calculate the levels of significance across time within cultivars. Dots indicate means and bars standard errors.

Regarding chitinase expression activity, cultivars Darselect, Festival, Galletta, and Stella exhibited the highest levels of expression post treatment at D4 (Figure 3), with Darselect again displaying the strongest response, being approximately 20 times higher than that observed in the controls (*P* < 0.05). Cultivars Archer and Keepsake showed more variable responses over time, with peak expression being observed post treatment at D2 and then trending downward. Finally, cultivars D’Light and Seascape exhibited reduced levels of expression post-treatment at D2 and D4 (Figure 3).

## Discussion

Strawberry is a widely sought after soft fruit crop that is susceptible to attack by *B. cinerea* from farm to market (Feliziani and Romanazzi 2016). To mitigate pre- and post-harvest losses attributable to this pathogen and the disease it causes (i.e., grey mold), producers have traditionally relied on chemical-based fungicides; however, evolved resistance, regulatory restrictions, and consumer demand for more sustainably produced fruits have prompted development of alternative, microbial-based solutions for disease management (Beckerman et al. 2023; Fernández-Ortuño et al. 2014; Hermann and Stenzel 2019; Pokomy et al. 2016; Samtani et al. 2019; Wang et al. 2017). In this study we evaluated the efficacy of *A. pullulans*, a yeast-like fungus that has shown considerable efficiency as an mBCA against grey mold and other pathogens of fruit crops (Di Francesco et al. 2023; Kunz et al. 2024; Temple et al. 2020). Using a panel of nine strawberry cultivars, we found that *A. pullulans* enhanced resistance against grey mold, albeit to varying degrees across the cultivar backgrounds tested. Complementary analyses also revealed signatures of *A. pullulans-*mediated induction of pathogenesis-related defenses, namely β-1,3-glucanase and chitinase activity. Patterns of induction however were also variable, with few cultivars displaying marked sensitivity to the fungal mBCA treatment.

Among cultivars tested, Darselect displayed the highest level of basal resistance to grey mold, followed closely by Festival, Galletta, Keepsake, Seascape, and Stella. These findings corroborate previous work assessing genotypic variation in grey mold resistance, as Bestfleisch et al. (2015) similarly found that Darselect ranked among the most resistant when 107 cultivars were challenged with the pathogen under both artificial and field conditions. Festival has also shown moderate resistance to fruit rot when evaluated under field conditions (Seijo et al. 2008). Interestingly, in our study, Darselect was the most sensitive cultivar to treatment with the mBCA *Aureobasidium*, with an observed sixty- and eighteen-fold increase in β-1,3-glucanase and chitinase gene expression, respectively. Combined, these data suggest that quantitative variation in strawberry cultivar resistance to *B. cinerea* and other fungal pathogens may be tied to their ability to effectively detect the interaction and defensive response mounted.

β-1,3-glucanase and chitinase are pathogenesis-related proteins whose production is often elevated following attack by fungal pathogens such as *B. cinerea*, or through induction by other stimuli. Both pathogenesis-related proteins target major components of the cellular wall of pathogenic fungi, β-glucans and chitin, which are well-known microbial-associated molecular patterns (MAMPs) that elicit these defenses when detected by a plant host (Newman et al. 2013). More specifically, β-1, 3-glucanases and chitinases are known to catalyze the hydrolysis of these cell wall components, breaking them down into smaller subunits (Grover 2012; Simmons 1994). Given that *Aureobasidium* is a fungus itself, it is not surprising perhaps that its application can effectively trigger these defenses; a response corroborated in another recent study involving application of heat-inactivated cells to strawberry (Adikaram et al. 2002), as well as pear using live culture (Zeng et al. 2024).

Beyond induction of pathogenesis-related proteins and other host-associated defenses, *Aureobasidium* may confer direct protection against *B. cinerea* through other modes of action, including antibiosis (Iqbal et al. 2023; Parafati et al. 2015; Zhang et al. 2010), competition for nutrients and space (Di Francesco et al. 2018; Janisiewicz et al. 2000; Klein and Kupper 2018), and mycoparasitism (Klein and Kupper 2018). Regarding antibiosis, a recent study in strawberry revealed that *Aurebasidium*-mediated protection against both *B. cinerea* and *Colletotrichum acutatum* J. H. Simmonds may be attributed to *Aureobasidium’s* secretion of extracellular proteases, exophilins, liamocins, and free fatty acids known to have antifungal properties (Iqbal et al. 2023). Through application of culture filtrates and use of Ultra-high performance liquid chromatography-mass spectrometry, the researchers found that these extracellular products can reduce *B. cinerea* and *C. acutatum* mycelial growth by upwards of 90 and 72%, respectively. For strawberry cultivars that didn’t display as strong of a β-1,3-glucanase and chitinase gene response, these compounds may play a more significant role in contributing to patterns of resistance observed.

Cultivar selection is an important consideration when planning for both strawberry planting and management in a production system. Beyond fruit characteristics and their desirability, genetic resistance to diseases must be considered, given wide variation among cultivars in their ability to withstand attack by pathogens such as *B. cinerea* (Bestfleisch et al. 2015). Treatment with the mBCA *Aureobasidium* can effectively reduce disease severity caused by *B. cinerea* across strawberry cultivars, however our data suggest that direct and indirect modes of action may vary in their relative importance in suppressing this pathogen. Continued analysis of *Aureobasidium* performance and defense mechanisms along with that of the strawberry host can allow for continued optimization of this sustainable tool for grey mold management.

**Table 1.** Within-cultivar post-hoc comparisons of conidiophore coverage between Control and mBCA treatments from estimated marginal means (emmeans).

| **Cultivar** | **Control_Median** | **Control_IQR** | **Control_Pct_Zeros** | **mBCA_Median** | **mBCA_IQR** | **mBCA_Pct_Zeros** | **Control_mBCA_Ratio** | **SE** | **z_ratio** | **p_value_Tukey** |
|---|---|---|---|---|---|---|---|---|---|---|
| Galletta | 0.5 | 0.5-1.2 | 23.3 | 0 | 0.0-0.5 | 60 | 4.671 | 2.05 | 3.508 | 0.0005 |
| D'Light | 4 | 2.0-5.2 | 8.3 | 0.5 | 0.0-2.0 | 33.3 | 3.555 | 0.92 | 4.904 | <0.0001 |
| Cabot | 2 | 0.5-4.0 | 23.3 | 0 | 0.0-0.5 | 63.3 | 2.341 | 0.856 | 2.325 | 0.0201 |
| Stella | 0.5 | 0.0-1.2 | 31.7 | 0 | 0.0-0.0 | 83.3 | 2.384 | 1.41 | 1.47 | 0.1414 |
| Keepsake | 0.5 | 0.0-1.0 | 38.3 | 0 | 0.0-0.5 | 65 | 1.873 | 0.914 | 1.286 | 0.1984 |
| Seascape | 0.5 | 0.0-1.0 | 31.7 | 0 | 0.0-0.5 | 53.3 | 1.645 | 0.694 | 1.179 | 0.2385 |
| Archer | 1 | 0.5-2.2 | 15 | 0 | 0.0-0.5 | 55 | 1.336 | 0.456 | 0.85 | 0.3951 |
| Festival | 0.5 | 0.0-1.0 | 35 | 0 | 0.0-0.5 | 65 | 1.091 | 0.493 | 0.194 | 0.8462 |
| Darselect | 0 | 0.0-0.5 | 51.7 | 0 | 0.0-0.5 | 70 | 0.582 | 0.316 | -0.998 | 0.3184 |

***Note.*** Estimated marginal means (emmeans) ratios (Control / mBCA) are back-transformed to the response scale and averaged across observers (Obs1 and Obs2) from the zero-inflated truncated negative binomial mixed model (glmmTMB, truncated\_nbinom2 family with log link; \$n = 1,080\$ ratings across 540 leaf discs and 90 plants). Hypothesis tests (z-ratios and Tukey-adjusted \$p\$-values) were conducted on the log scale; ratios \$> 1\$ indicate higher expected severity under Control than under mBCA.

## Acknowledgments

We thank Nate Ducasse and Alec Hay of Utah State University (USU) for assisting with greenhouse management and strawberry plant care. We also thank five anonymous reviewers for comments that improved the quality of the manuscript. This work was supported by the National Institute of Food and Agriculture, U.S. Department of Agriculture (USDA), under Grant G313-21-W8612 through the Western Sustainable Agriculture Research and Education program under Project SW21-923. Additional support was provided by the National Science Foundation (DBI-1950299), USU, USU Extension, and the Utah Agricultural Experiment Station (UAES), with the study being approved as UAES journal paper #9932.

